# Aerial insect monitoring potential of the Video In Situ Snowfall Sensor (VISSS)

**DOI:** 10.64898/2026.12.23.776590

**Authors:** Freya I. Addison, Lina v. Wedel, Roel van Klink, Heike Kalesse-Los, Ronny Richter, Moritz Lochmann, Johannes Quaas, Maximilian Maahn

## Abstract

This research explores the potential to monitor flying insects using high-frequency optical images from the Video In Situ Snowfall Sensor (VISSS), an instrument built to measure snowflakes. Most established monitoring techniques for insects rely on trap-based sampling that is labour-intensive and often lethal. Here, we present a proof-of-concept non-destructive continuous monitoring approach based on optical imaging and automated image analysis. The VISSS records shadow images of objects in a volume of about 75 × 75 × 60 mm^3^ with two perpendicular cameras at 140 frames per second and a resolution of 58.82 μm. We developed an image processing chain that detects insects, removes raindrops (no snow occurred during the measurement period), follows each insect through consecutive frames, matches the views of the two cameras and estimates body length, forewing length and dry mass. For a proof-of-concept study, the VISSS was operated next to a Malaise trap in the Leipzig floodplain forest, Germany, from June to October 2024. In 2 729 hours of observations, 51 349 insects were seen by both cameras, from which concentrations can be derived (0.4 insects per m^3^ by day on average). During daytime, the insect detection rate increased with temperature and decreased with humidity, with rain duration and after the onset of moderate and heavy rain. Weekly VISSS dry mass correlated with the Malaise trap biomass (*ρ* = 0.67), mainly through the common decrease in autumn. At night, the insect detection rate was 13.5 times higher than by day, which we attribute mostly to attraction by the instrument’s light. The VISSS therefore provides calibrated daytime insect concentrations and sizes at 10-min resolution, while nocturnal observations are qualitative rather than quantitative.

## Introduction

Insect biomass and diversity are often used as indicators of ecosystem health [1]. With the widespread declines of insect populations [2, 3], long-term insect monitoring is a vital tool to establish their causes and to identify areas of critical concern and hotspots of activity and diversity. Insect monitoring programmes are sparse, and the International Union for Conservation of Nature (IUCN) cannot assess the extinction risk of most insect species because data are lacking [4, 5] and an estimated 80 % of insect species have not even been formally described [6].

Traditional methods of insect monitoring are spatially and temporally constrained [7]. An example is the Malaise trap, which is destructive and labour-intensive, samples a volume of the order of one to two cubic metres, and integrates over periods determined by manual sampling intervals. The Malaise trap can be combined with DNA metabarcoding for species identification [8].

Remote sensing instruments developed for meteorology also observe insects. Weather radars detect insect migration over large areas [9–11], dedicated entomological radars resolve individual insects as well as aerial insect density [12], and vertically pointing cloud radars observe aerial insect densities in the atmospheric boundary layer [13]. These instruments sample continuously with a high temporal resolution of the order of minutes, but because of their large observation volume, their taxonomic resolution is often low. In addition, the lowest part of the atmosphere, from the ground to the forest canopy or even higher, is usually missed because of the operational constraints of the instruments [14]. Alternative, less labour-intensive methods for observing insects are being explored beyond the standard trapping, visual surveys and acoustic monitoring [7, 15].

Automated monitoring methods have become standard for large mammals, exemplified by the widespread use of camera trapping [16–18]. Comparable approaches for insect monitoring are still under development [15, 19]. In agricultural settings and pest monitoring, optical sensors are being used with some success [20, 21], and case studies show the potential of insect monitoring, for example for identifying moths [22, 23].

Continuous monitoring close to the ground can fill a gap in observations and answer questions such as when insects of different sizes are active during the day, how quickly they respond to temperature, wind or rain, how the aerial insect biomass changes over hours, and whether brief activity peaks or weather-driven pauses are represented in weekly trap samples. Diel activity patterns vary with taxon, habitat and weather [24, 25], but size-resolved diel cycles are rarely observed directly.

This paper explores insect monitoring with a meteorological instrument developed for snowfall, the Video In Situ Snowfall Sensor (VISSS) [26] (Fig. 1a). Insects are similar in size to snowflakes, so the VISSS also captures insects flying through its observation volume (Fig. 1c). The research conducted here is a proof-of-concept study that analyses the potential and scope of insect monitoring using the VISSS. Although the VISSS does not overcome the spatial constraints of traditional monitoring methods, as it covers only a small volume of air, its temporal resolution is much higher than that of most other devices, which gives multiple frames of the same insect and observations of diel patterns. The snowfall processing of the VISSS [26] derives the number and size distribution of snowflakes. In this study, we show how this processing can be adapted to insects. To further assess the potential of the VISSS for aerial insect monitoring, the instrument was deployed alongside a Malaise trap from June to October 2024 in the Leipzig floodplain forest in Saxony, Germany (Fig. 1b). We ask (i) which insects the VISSS can count and size, (ii) how insect activity varies with time of day, size and weather, and (iii) whether the VISSS reproduces the temporal variability of the Malaise trap.

**Fig 1.**
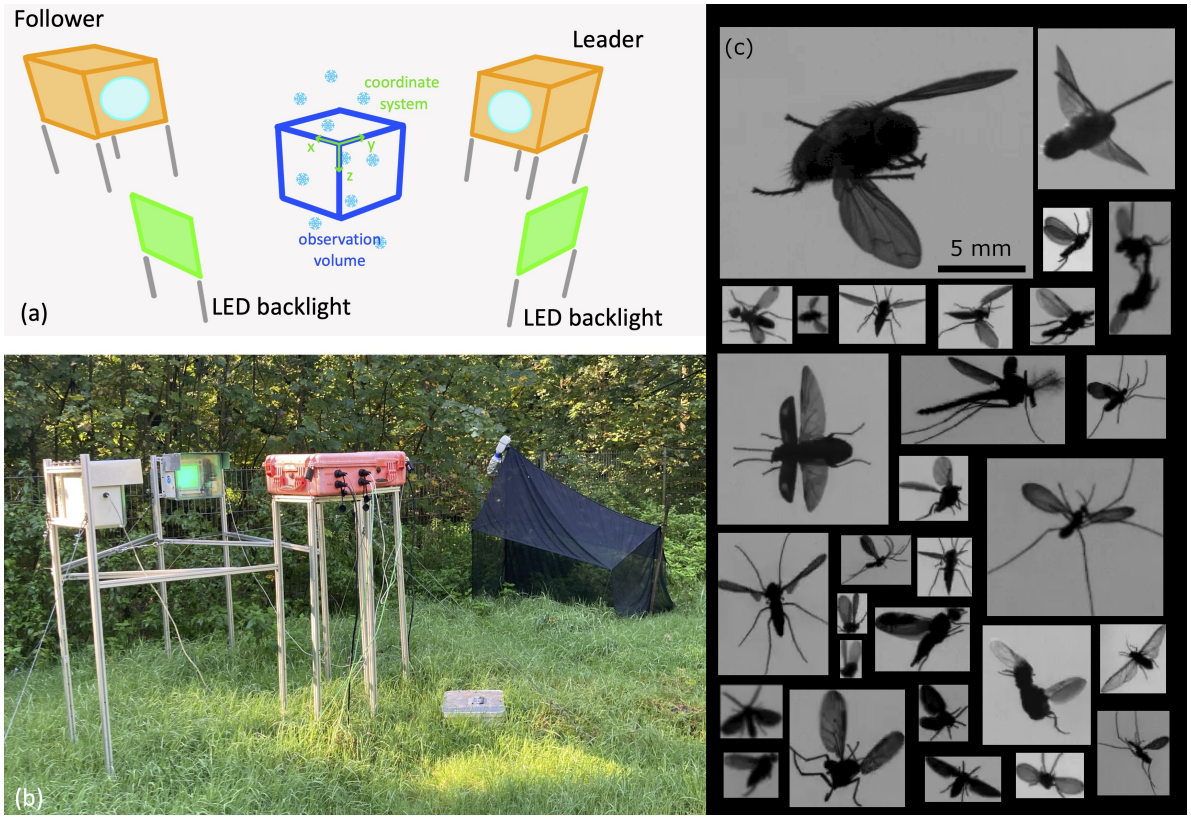
Instrument and site. (a) Concept drawing (not to scale) of the VISSS showing the observation volume shared by the two cameras [26]. (b) VISSS (left) and Malaise trap (right) on 9 October 2024 at the LCC, Leipzig, Germany. Photo: Freya I. Addison. (c) Example images of insects observed by VISSS instruments at the LCC, Hyytiälä (Finland), Ny-Ålesund (Svalbard), Gothic (Colorado, USA) and Gochang (Korea).

## Materials and methods

### Site

The VISSS was operated in a small clearing within the Leipzig Canopy Crane (LCC) facility in Leipzig’s floodplain forest in Saxony, Germany (51.367°N, 12.30°E, 113 m MSL), next to an existing Malaise trap that is part of a long-term monitoring programme [27]. The Leipzig floodplain forest is one of the largest remnant hardwood floodplain forests in Central Europe [28] and is classified as a temperate deciduous floodplain forest (Querco-Ulmetum). The forest is dominated by pedunculate oak (*Quercus robur*), European ash (*Fraxinus excelsior*), small-leaved lime (*Tilia cordata*), sycamore maple (*Acer pseudoplatanus*), hornbeam (*Carpinus betulus*), and elm (*Ulmus* spp.) [29], and supports a highly diverse arthropod fauna that has been the focus of long-term biodiversity and canopy ecological research at the LCC [30, 31]. The VISSS was located about 125 m from the river Neue Luppe, on the border of the nature reserve NSG Burgaue (Fig. 1b), from 11 June to 9 October 2024 (121 days). No field permit was required, because the measurements took place at a site of Leipzig University.

### Instruments

#### VISSS

The VISSS is an optical instrument with two perpendicular cameras with telecentric lenses, focused on a common observation volume (Fig. 1a, Table 1). The first-generation VISSS used here has an observation volume of 75.2 × 75.2 × 60.1 mm^3^, about 1.7 m above the ground. Two green LED backlights (530 nm) illuminate the scene, so that objects in the observation volume, such as insects or raindrops, appear as shadows with a resolution of 58.82 μm per pixel. The backlights flash synchronously with the camera exposure, 140 times per second for 60 μs each, so that the light is on for less than 1 % of the time (duty cycle). The short exposure freezes the motion of insects and raindrops, which can be followed over consecutive frames. Objects outside the common observation volume are seen by one camera only and appear the more blurred the further they are from the focal plane. The VISSS is an open-source instrument; the hardware plans of an updated generation [32, 33] and the software [34] are openly available.

**Table 1.** Technical specifications of the VISSS (first generation).

|  |  |
|---|---|
| Pixel resolution [µm px<sup>-1</sup>] | 58.82 |
| Observation volume (w × d × h) [mm<sup>3</sup>] | 75.2 × 75.2 × 60.1 |
| Frame size [px<sup>2</sup>] | 1280 × 1024 |
| Frame rate [s<sup>-1</sup>] | 140 |
| Effective exposure time [µs] | 60 |
| Backlight wavelength [nm] | 530 (green) |
| Working distance [mm] | 227 |
| Camera | Teledyne Genie Nano M1280 Mono |
| Lens | Opto Engineering TC12080 |

The backlights are the only source of light in the forest at night. Most Diptera and Hymenoptera are not strongly attracted by green light [35], but Coleoptera and Lepidoptera are [36], and flashing light may disorientate nocturnal insects [37]. The orange camera housings could attract insects that respond to flower colours, as exploited by pan traps and camera platforms [38]; orange is used to target a few pests such as the carrot fly. The housings are about 20 cm away from the observation volume, and we did not find indications of such an attraction. The housings and the frame may also obstruct some flight paths.

#### Malaise trap

A Malaise trap is a tent-like device (Fig. 1b) that directs low-flying insects into a container with 80 % ethanol. The biomass of the catch was weighed with a precision balance (Quintix 313-1S, Sartorius) after air-drying for 10 minutes to remove the surface ethanol, so that the biomass is the wet mass of the drained catch. The trap was emptied weekly (17 weekly samples, 263 g in total). In addition, it was sampled at shorter intervals from 11 to 14 June 2024.

#### Meteorological observations

Standard meteorological observations of air temperature, relative humidity, and precipitation were obtained at 10-min intervals from the weather station located at the top of the Leipzig Canopy Crane (LCC) using a WXT520 weather sensor (Vaisala, Finland) [39], about 200 m from the VISSS and the Malaise trap and about 40 m higher, above the canopy. The wind above the canopy is not representative of the wind at the VISSS below the canopy, and the weather station measures the rain above the canopy, before interception. The logger runs on CET (UTC+1 h), and the time stamps mark the end of each 10-min interval, as derived from the radiation and from the VISSS raindrop counts (see below). Fig. 2 gives an overview of the weather during the campaign: the temperature was 19.5 °C on average and ranged between 5.7 and 34.5 °C, and 267 mm of rain fell, with at least 1 mm on 32 days.

**Fig 2.**
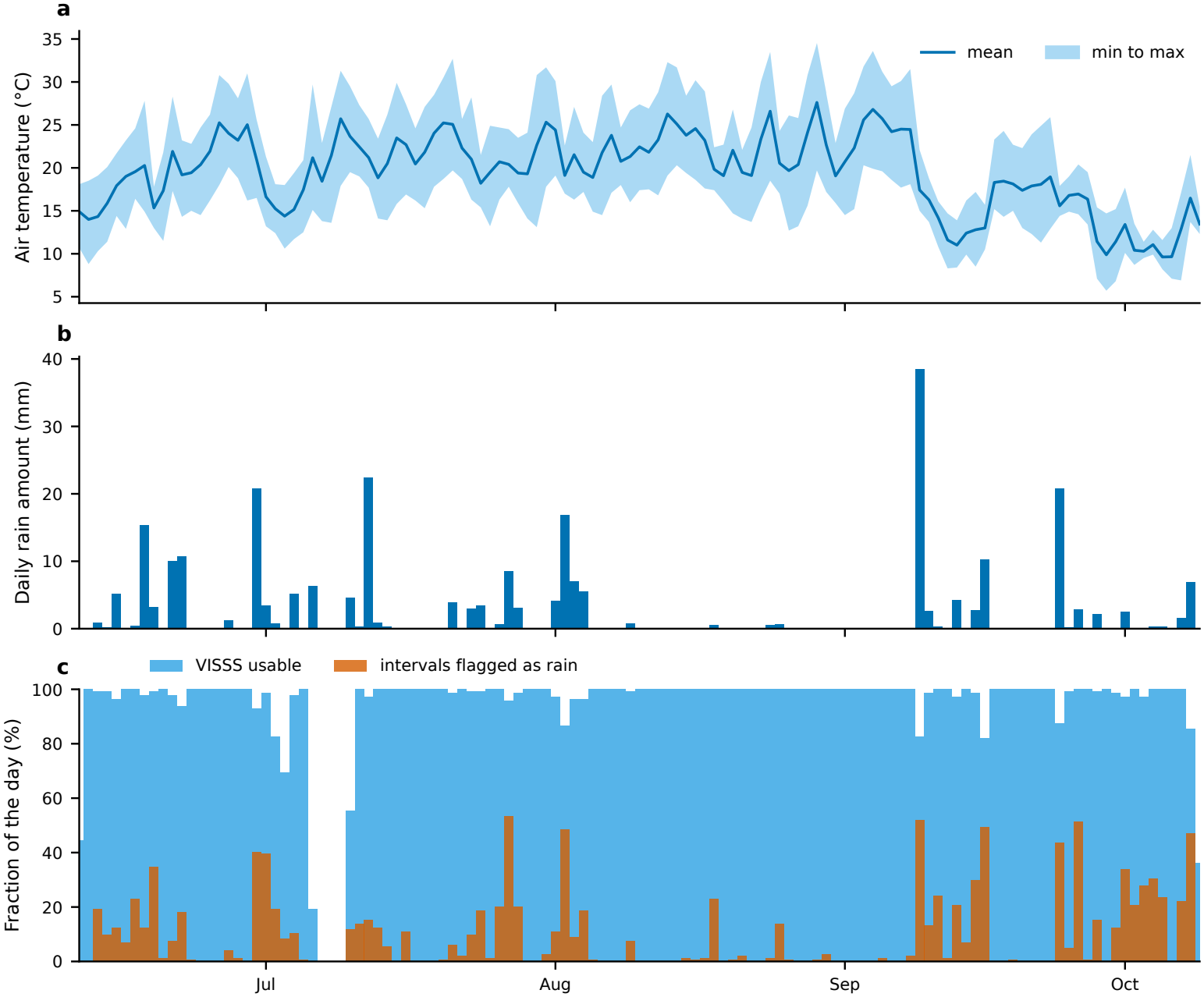
Weather and data availability. (a) Daily minimum, mean and maximum temperature and (b) daily rain amount at the top of the Leipzig Canopy Crane. (c) Fraction of each day with usable VISSS observations (both cameras recording, not drop-rich) and fraction of 10-min intervals flagged as rain by the VISSS.

#### Image processing

The snowflake identification process introduced in [26] was adapted for quantitative insect observations, because insects have transparent wings and more irregular flight paths than snowflakes (Fig. 3). The insect processing reuses the VISSS software library (VISSSlib version 1.2.3, [34]) for reading the data, background subtraction and camera geometry, and adds insect-specific steps in a separate package (VISSSinsects version 0.1.0, [40], https://github.com/maahn/VISSSinsects). The processing consists of the following levels; the parameters are listed in Table A1 in the Appendix.

**Fig 3.**
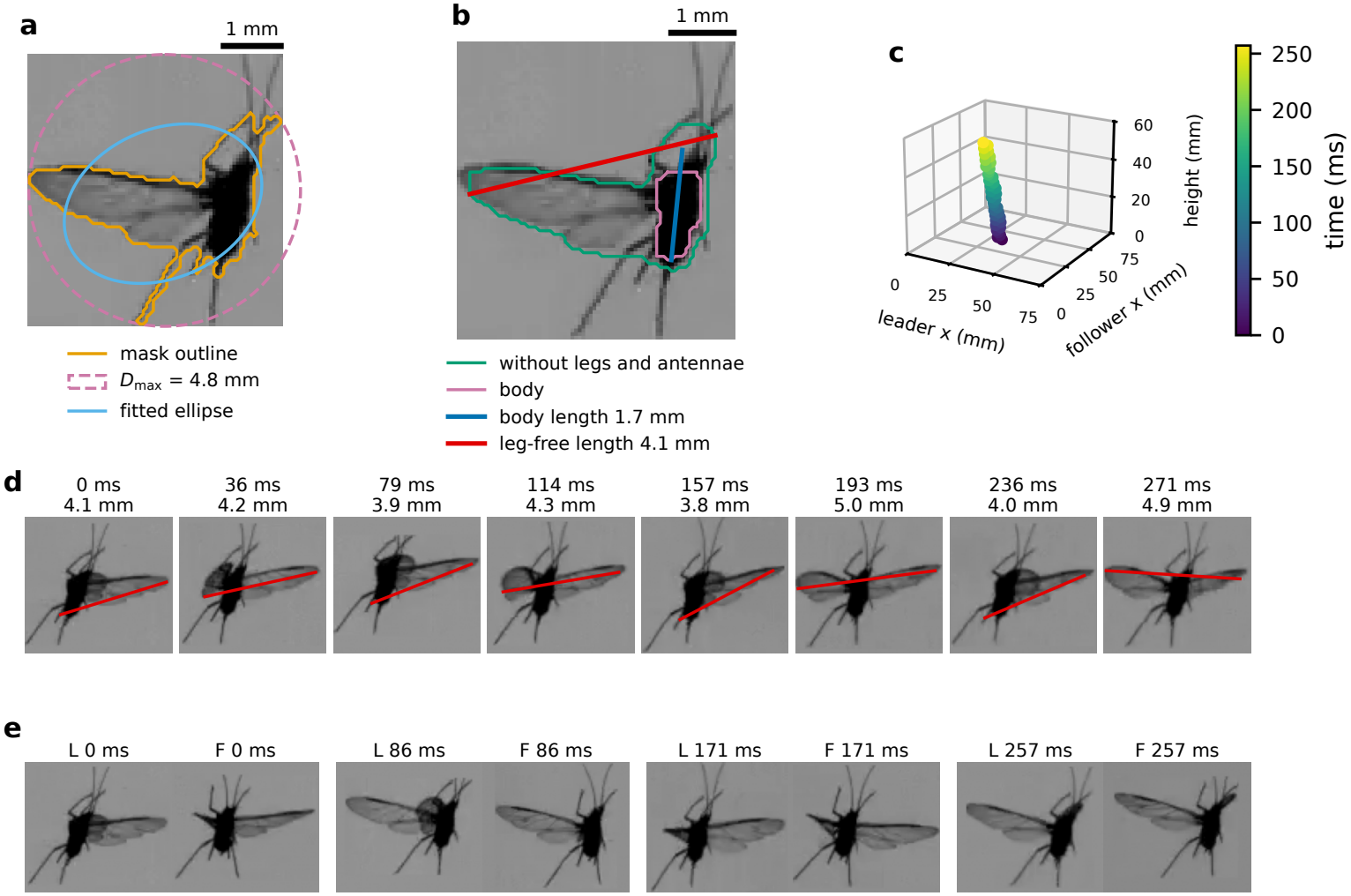
Processing of one insect. (1 July 2024, 11:14 UTC, seen in 39 frames by the leader and 39 frames by the follower camera within 277 ms, 37 matched pairs). (a) Level 1 detection on the sharpest leader frame: outline of the filled insect mask, smallest enclosing circle (*D*_max_) and ellipse fitted to the outline. (b) The same frame: the darkest part without thin structures such as veins and legs is the body (outline) with the body length (major axis of the ellipse fitted to the body); the mask without legs and antennae (opened with an ellipse of 8 pixels) and its longest extent, the leg-free length. (c) Flight path of the insect in three dimensions, coloured by time: the cameras look from perpendicular horizontal directions, so that each matched pair gives one horizontal coordinate from the leader and one from the follower image, and the height; the axes span the images of both cameras. (d) Leader images along the track (Level 2) with the leg-free length of each frame. (e) Matched pairs of leader (L) and follower (F) images (Level 2.5). The Level 3 values are *D*_max_ = 6.0 mm (maximum over the frames) and body length 1.8 mm (90th percentile); the median leg-free length of the 39 frames, 4.2 mm, divided by 1.49 gives an FWL of 2.8 mm and a dry mass of 0.62 mg.

##### Level 1: detection

Moving objects are separated from the background with the K-nearest-neighbours background subtraction of OpenCV [41]. Because the wings of an insect are often fainter than its body, the foreground mask used by VISSS processing would break an insect into several parts. The mask is therefore cleaned with a morphological opening, and contours closer than 10 pixels are grouped into one object. A final opening with a 3 × 3 pixel ellipse removes single pixels and thin structures at the margin without shrinking the remaining parts. Objects smaller than 15 pixels (0.88 mm) or with a contrast below 50 grey levels are discarded, as are objects that touch the image border. For each object, the maximum dimension *D*_max_ (diameter of the smallest enclosing circle), area, perimeter, aspect ratio of a fitted ellipse and a sharpness index are derived (Fig. 3a). The sharpness index is the variance of the Laplacian of the image [26]; it is high for sharp objects in the focal plane and low for defocused ones. Body and wings are separated by their grey level, assuming that the body is darker than the partly transparent wings. Wing veins and legs can be as dark as the body but are thinner, so they are removed from the dark region with a morphological opening, whose elliptical kernel is 60 % of the thickness of the dark region (twice the largest distance from its edge); the largest remaining dark part is the body. The body length is the major axis of an ellipse fitted to the body (Fig. 3b). To estimate the forewing length (FWL) in Level 3, the leg-free length is measured: the object is opened with an elliptical kernel of 8 pixels, which removes legs and antennae (2–3 pixels wide) but keeps body and wings, and the longest extent of what remains (the largest distance between two of its pixels) is the leg-free length (Fig. 3b). It spans body and wings and changes from frame to frame with the wingbeat and the orientation of the insect (Fig. 3d). Blurred objects outside the common observation volume are detected and tracked as well, but only insects in the common observation volume are analysed (Level 3). To limit the processing time during periods of heavy rain, frames whose foreground mask contains more than 1 000 separate objects are skipped, which concerns only 0.0026 % of the frames in the analysed intervals.

##### Removal of raindrops

Raindrops are round, whereas insects rarely are. Both cameras look horizontally, so that a drop is seen from the side: small drops are nearly spherical, larger ones are flattened, with a ratio of height to width of about 0.75 at a diameter of 4.5 mm [42], and the fall of the drop during the exposure stretches its image vertically by up to about half a millimetre. Detections with an aspect ratio (minor to major axis of an ellipse fitted to the outline) above 0.75 and a complexity below 1.15 are therefore classified as round and removed before tracking; the complexity is the ratio of the perimeter to the perimeter of the circle with the same area. In rain intervals, this removes about 80 % of the detections, and on dry days 3–6 %, mostly defocused insects that appear as round blobs; these insects can still be counted from their other frames. Overall, 53.1 % of the 86 614 815 detections were removed.

##### Level 2: tracking

An insect usually appears in many consecutive frames, and mostly only one insect is in the image at a time. Detections of one camera are therefore linked to tracks frame by frame (Fig. 3c, d). A detection continues an existing track if it is at most 140 frames (1.0 s) later and at most 150 pixels away. If several detections and tracks compete, they are assigned with the Hungarian algorithm [43], similar to the snowfall processing of the VISSS, using a cost that combines the distance (relative to the limit of 150 pixels), the size ratio and the time gap. Detections in the same frame whose bounding boxes are closer than 10 pixels are parts of one insect (for example body and wing) and are merged, as are tracks that run side by side at the same time. The limits for the time gap and the distances were derived from the statistics of consecutive detections and manually checked with insect images. An insect that leaves the image for more than one second, or that returns later, starts a new track and is counted again. In rain, neighbouring blurred drops can be detected as one object that is not round, which the algorithm mistakes for an insect, and several such objects can be linked to one track. These false insects can be recognised by their tracks: because a drop crosses the image within one frame, such a track consists mostly of isolated frames, whereas an insect is seen in runs of consecutive frames, also when it leaves the image briefly. Insects whose tracks have fewer than 50 % of their frames with a detection in an adjacent frame are therefore left out (700 190 objects, 90 % of them in drop-rich intervals).

##### Level 2.5: matching the cameras

An insect in the common observation volume is seen by both cameras. Pairs of detections of the two cameras are matched using the methods of the VISSS software [26]: their vertical positions, bounding box heights and capture times have to agree within Gaussian uncertainties. A leader and a follower track that share at least one matched pair are the same insect (Fig. 3c, e). An insect that leaves the image of one camera and returns while the other camera sees it all the time has several tracks in the first camera; such a track is joined to the insect if it shares at least 2 matched pairs with the insect’s track in the other camera and does not overlap in time with the insect’s other tracks. An insect seen by both cameras is thus counted once.

##### Level 3: grouping insects

Level 3 contains one record per insect with its time, number of frames, size, blur and quality flags (Table 2). All statistics in this paper use the insects in the common observation volume: insects that were matched in at least 3 frames, i.e. seen by both cameras at the same time. Insects matched in only one or two frames mostly clipped the edge of the common volume, where both cameras saw them at the same time only in these frames; including them would increase the number of daytime insects by 49 %, but the total time of insects in the common volume, and thus the concentration (see below), by only 2.9 %. Using only insects in the common volume has three advantages. First, the sampling volume is defined by the geometry: it is the volume in which an insect of the given size is completely inside the images of both cameras, 0.27 L for the median insect and at most 0.33 L, computed with the VISSS software [26]. Each insect is therefore weighted with the inverse of its volume, which gives concentrations (insects per m^3^) and corrects for the smaller observation volume of large insects. Second, a raindrop crosses the image within one frame and is therefore not matched in several frames, except when the cameras record very many drops (see below). Third, no sharpness threshold is needed: the focal planes of both cameras run through the common volume, so that matched insects are mostly imaged sharply by at least one camera. Body length and FWL are taken from the sharper of the two cameras. The body length varies from frame to frame with the orientation of the insect, and the body/wing split fails in single frames. The body length of an insect is therefore the 90th percentile of the values of its frames, excluding values larger than the *D*_max_ of the frame. To estimate the FWL of an insect, we measured the FWL of 103 insects manually in the frame where the forewing could be identified best and found that the FWL is approximated by the median leg-free length of its frames divided by 1.49 (Fig. 4). For the median, frames with less than half the median *D*_max_ of the insect (likely fragments) and leg-free lengths much shorter than *D*_max_ (a piece of a leg tracked with the insect) are left out. With this method, the FWL of 71 % of these insects is within 20 % of the manual value (Spearman *ρ* = 0.85). The dry mass *W* is estimated from the FWL with the general relationship of [44], which was derived for Neotropical Ichneumonidae,

**Table 2.** Properties of each insect (Level 3). Sizes and the sharpness index are taken from the camera with the sharper images.

|  |  |
|---|---|
| Time | start and end of the track (first and last frame in either camera) |
| Number of frames | frames with a detection, per camera |
| Matched pairs | frames in which both cameras saw the insect (Level 2.5) |
| Sharpness index | median over the frames of the variance of the Laplacian |
| *D*<sub>max</sub> [mm] | maximum over the frames of the diameter of the smallest enclosing circle |
| Observation volume [L] | common volume of both cameras for the median *D*<sub>max</sub> of the frames |
| Body length [mm] | 90th percentile over the frames of the major axis of the ellipse fitted to the body |
| Leg-free length [mm] | median over the frames of the longest extent without legs and antennae |
| FWL [mm] | leg-free length / 1.49 (Fig. 4) |
| Dry mass [mg] | from the FWL (Eq. 1) |

**Fig 4.**
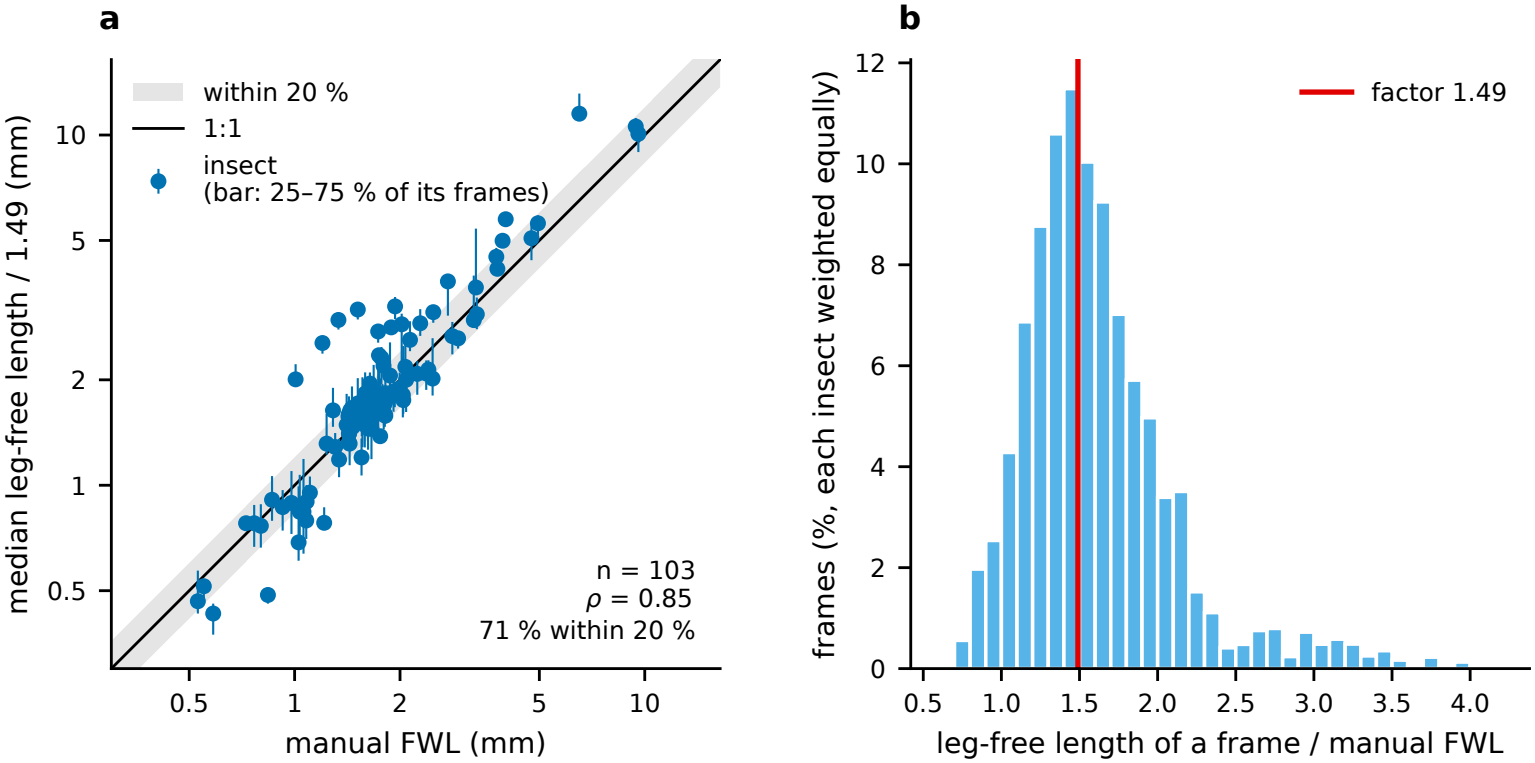
Calibration of the forewing length (FWL) with 103 insects measured manually. (a) FWL from the median leg-free length of the frames of an insect divided by 1.49 against the manual FWL; the bars span the 25th to 75th percentile of the frames, the shading *±*20 %. (b) Leg-free length of each of the 3 630 frames divided by the manual FWL of its insect, each insect weighted equally; the line marks the factor 1.49.

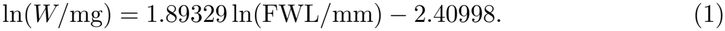

A relationship with body length gave implausibly large dry masses (median more than four times larger) and a weaker correlation with the Malaise biomass. Group-specific relationships [45] would be more accurate but require a taxonomic identification.

##### Rain flag

Besides removing raindrops, the VISSS also identifies rain. A raindrop crosses the image within one frame, whereas a round-looking insect stays for several frames. Round detections without any other detection within 60 pixels in the 2 frames before and after are therefore counted as drops. An interval is flagged as rain if one camera recorded at least 20 drops that make up at least 10 % of its detections, or at least 30 000 drops whatever their share, because only isolated drops are counted and few drops are isolated when they are that numerous. Compared with the weather station, the flag detects 96 % of the intervals with rain at the weather station (99 % of those with at least one minute of rain), and flags 1.1 % of the intervals that are more than one hour away from any rain at the weather station. Many of the flagged intervals without rain at the weather station lie 20–40 minutes before the weather station reports rain, so that the VISSS detects the onset of rain events earlier than the weather station, which requires a minimum precipitation of 0.01 mm.

### Data analysis

An interval is usable if both cameras recorded it, so that the observation volume is the same in all usable intervals, and if neither camera recorded at least 30 000 drops within the 10 minutes (drop-rich intervals). In drop-rich intervals, the detections are so dense that the drops of successive frames are linked into tracks of hundreds of frames, and some of these tracks are matched by chance in a few frames. The 201 drop-rich intervals contain 1 590 such objects in the common volume, mostly small (median *D*_max_ 1.7 mm) and concentrated in a few intervals with up to several hundred objects, so all drop-rich intervals are treated as not usable. In intervals with fewer drops, no such accumulation of small objects was found. Of the 17 258 10-min intervals from the start to the end of the recording, 16 373 (95 %, 2 729 hours) are usable. The remaining 885 intervals (5.1 %) were not recorded by both cameras (including the gap from 6 to 10 July), could not be processed, were drop-rich or fell into the installation of the instrument; 20 % of the intervals with rain at the weather station and 4 % of the dry intervals are not usable. Of the 248 recorded intervals with at least 0.2 mm of rain per 10 minutes at the weather station, 142 were drop-rich and 106 are usable. Insect detection rates (insects per hour) are normalised by the usable time, not by calendar time.

The mean concentration *c* (insects per m^3^) is the time average of the number of insects in the common volume, divided by the volume. Each insect contributes its time in the volume (the number of matched frames divided by the frame rate), divided by its size-dependent observation volume *V*_*i*_:

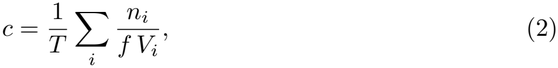

where *n*_*i*_ is the number of matched frames of insect *i, f* = 140 s^−1^ the frame rate and *T* the usable time. Unlike the insect detection rate (insects per hour), the concentration does not depend on how fast the insects fly through the volume, and the dry mass concentration (mg m^−3^) follows by weighting each insect with its dry mass.

Insect detection rates are given as insects per hour of usable observation. The diel cycle uses local mean solar time (UTC plus 49 minutes at 12.30 °E), so that 12:00 is close to solar noon throughout the campaign. For each hour of the day (2-h bins for the size classes), the insect detection rate is first computed for each day from its usable 10-min intervals in that hour, and the diel cycle is the mean of these daily values over all days, so that every day has the same weight regardless of how many of its intervals were usable. The coloured shading in the figures is the 95 % confidence interval of this mean. Insect detection rates on consecutive days are similar: depending on the hour, the correlation between the insect detection rates of one day and the next (lag-1 autocorrelation) is 0.13 to 0.73. This is partly due to the seasonal course of the insect detection rate, which is high in summer and low in October, but the autocorrelation remains when that course is removed. A standard error computed over days, which assumes independent days, would therefore underestimate the uncertainty. Instead, the interval is obtained with a moving-block bootstrap [46]: the campaign is resampled in blocks of 7 consecutive days, drawn with replacement until its length is reached, the diel cycle is computed for each of 4 000 such resamples, and the shading spans the central 95 % of them. For the size classes, the normalisation by the 24-h mean is repeated in every resample. Day and night are separated by the daily sunrise and sunset. Because the nocturnal counts are dominated by light attraction (see Results), the relationships with weather, the Malaise trap and rain are analysed separately for day and night. Correlations are given as Spearman’s rank correlation *ρ*, because the relationships are not linear. The figures also show averages in bins: medians for daily values, and means with their standard error (SE) for 10-min intervals, because most of these contain no or one insect. Daily and weekly values are autocorrelated, so their *p* values are computed with an effective number of pairs that accounts for the autocorrelation of both series, summed over lags up to 20 % of the series length [47]. For the daily mean temperature, for example, the 117 days correspond to 22 effective pairs. For the comparison with the Malaise trap, the VISSS counts and dry mass were summed over the daytime (or nighttime) intervals of each Malaise sample and divided by the usable daytime (or nighttime) hours of that sample. Note that a distinction between night and day is not possible for the Malaise data.

Rain events are derived from the weather station: a rain event is a sequence of 10-min intervals with rain, with dry gaps of at most 30 minutes, preceded by at least one hour without rain. Rain events are classified by their peak 10-min rain rate as light (< 2.5 mm h^−1^) or as moderate and heavy (≥ 2.5 mm h^−1^) [48], which are combined because there are few of them. The response of the insects is described by the relative insect detection rate: the insect detection rate after the rain onset divided by the mean insect detection rate in the hour before the onset of the same rain event (60 to 10 minutes before). A value below 1 means fewer insects than before the rain. The relative insect detection rate is computed in 30-min bins, and the median over rain events is given with a 95 % bootstrap interval (5 000 resamples of the rain events). Because the relative insect detection rate can differ from 1 even without rain, for example due to the diel cycle, it is compared with that of dry control onsets at the same time of day up to 10 days before or after each rain event.

## Results

### What the VISSS observes

During the campaign, the VISSS recorded 86 614 815 object detections, which were linked into 2 041 141 tracks, mostly of blurred objects outside the common observation volume. In the usable intervals, 51 349 particles were in the common observation volume (matched in at least 3 frames), 5 218 by day and 46 131 at night; we refer to them as insects in the following. They had a median *D*_max_ of 4.5 mm, a body length of 2.0 mm and an FWL of 1.8 mm, corresponding to a dry mass of 0.26 mg. The mean concentration was 0.4 insects per m^3^ by day and 10.7 per m^3^ at night.

### Diel cycle

The insect detection rate has a pronounced diel cycle (Fig. 5). During daytime it increases from a minimum of 1.0 insects per hour after sunrise to 5.3 per hour in the afternoon (16.5 h local solar time). After sunset it increases by about an order of magnitude to 75 per hour around midnight. On average, the nocturnal insect detection rate was 13.5 times the daytime insect detection rate (42.6 versus 3.2 insects per hour), and 90 % of the insects were observed at night, although only 1 082 of the 2 729 usable hours were at night. During the day, 66 % of the 10-min intervals contained no insect in the common volume.

**Fig 5.**
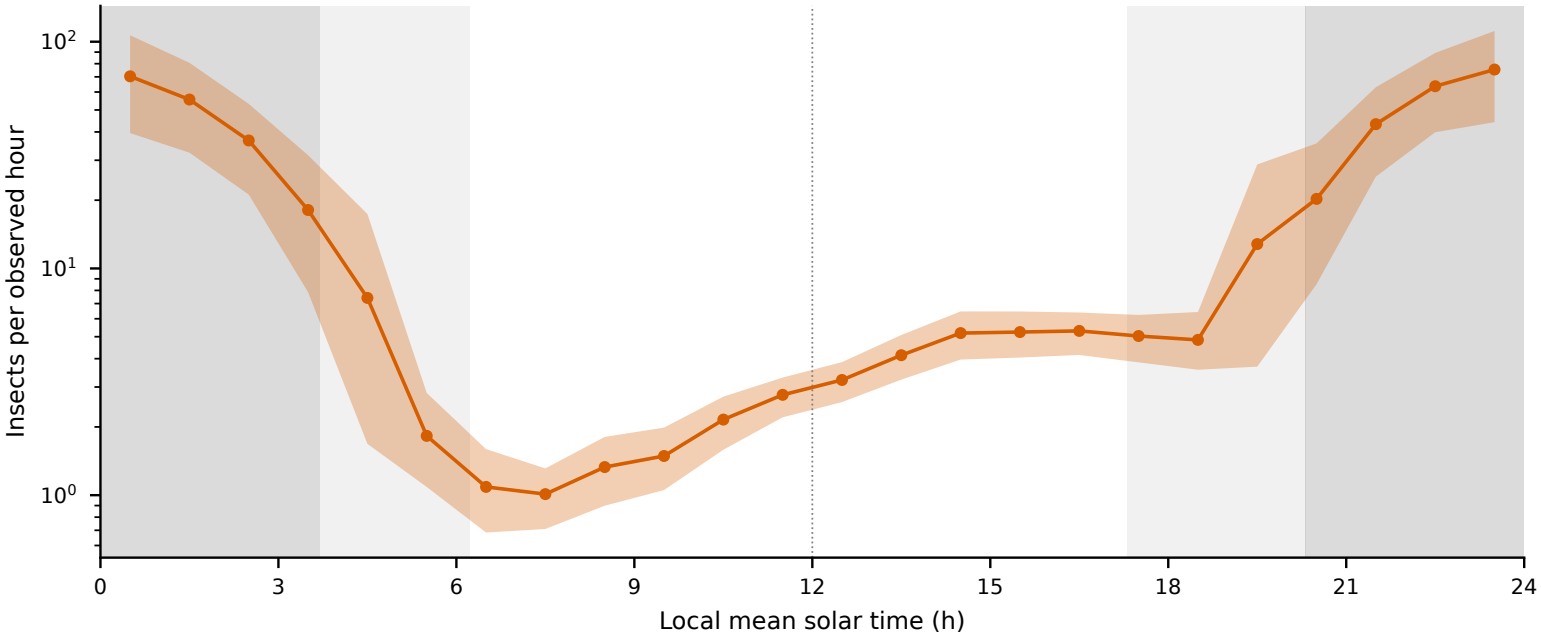
Diel cycle. Insect detection rate in the common observation volume per usable hour as a function of local mean solar time, mean over days (logarithmic axis) with its 95 % block-bootstrap confidence interval (coloured shading). Dark grey: night throughout the campaign; light grey: range of sunrise and sunset between June and October.

Insects stayed longer in the image at night, which indicates that the nocturnal maximum is caused by the light of the VISSS rather than by natural activity: insects larger than 2.5 mm were seen in a median of 73 frames at night but 28 frames by day, as expected for insects that hover or circle in front of the light, whereas the time that smaller insects stayed in the image changed much less (38 versus 30 frames). Light attracts many nocturnal insects [49], and the flashing backlights are the only light source in the forest. An insect that circles the instrument leaves and re-enters the image and is then counted several times, because tracks are not continued after a gap of more than one second. The nocturnal counts are therefore not comparable with the daytime counts. The following sections focus on daytime observations and give the nocturnal results for comparison.

The diel cycle depends on size (Fig. 6). All classes had their maximum at night, but the daytime part differed. The smallest insects (dry mass below 0.2 mg) were the only dry mass class with a clear daytime cycle, rising from the morning to an afternoon maximum. The nocturnal maxima of the smallest and the largest dry mass classes were the weakest (2.8 and 2.9 times their 24-h mean, compared with 4.1 for 0.2–0.5 mg). Relative to their 24-h mean, insects with a body length of at least 4 mm were the most active by day and had the weakest nocturnal maximum (2.4 times their 24-h mean, compared with 4.1 for 2–3 mm). The strong nocturnal maxima of the intermediate classes are consistent with light attraction of nocturnal insects, whereas small diurnal insects such as many Diptera and Hymenoptera are less attracted [35, 36].

**Fig 6.**
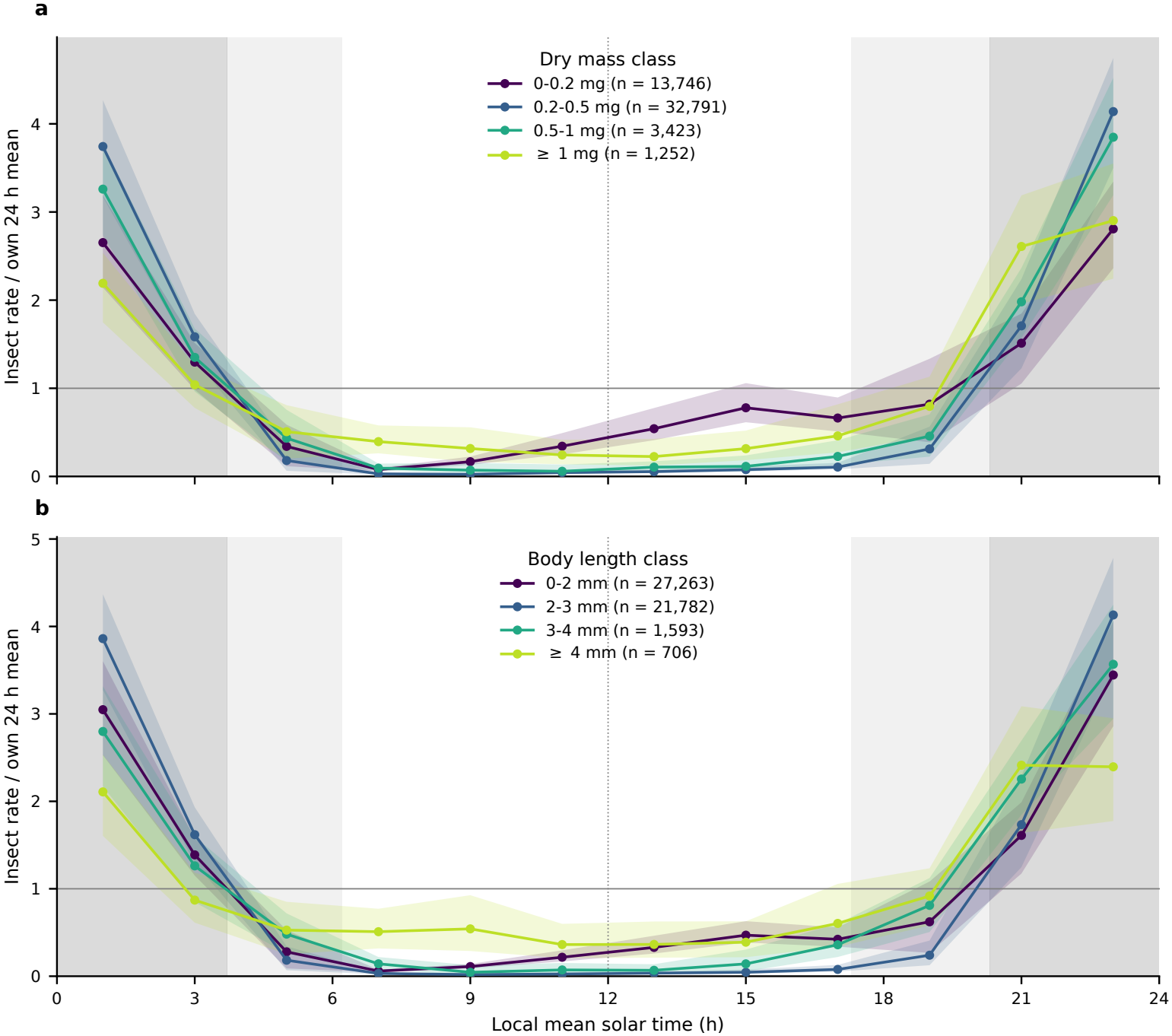
Size-resolved diel cycle. Insect detection rate in the common observation volume in 2-h bins, normalised by the 24-h mean of each class, for classes of (a) dry mass estimated from the forewing length and (b) body length. Mean over days with its 95 % block-bootstrap confidence interval (coloured shading); the number of insects per class is given in the legend. Grey background as in Fig. 5.

### Meteorological conditions

Daytime insect detection rates increased with temperature and decreased with humidity and rain duration (Fig. 7). The daily daytime insect detection rate correlated with the daily mean temperature (*ρ* = 0.80, *p* < 0.001, *n* = 117 days) and the daily maximum temperature (*ρ* = 0.78). The insect detection rate increased from less than one insect per hour at daily mean temperatures around 11 °C to about three per hour at 20 °C and five per hour at 25 °C. Humidity (*ρ* = −0.68) and rain duration (*ρ* = −0.43) were negatively correlated with the insect detection rate, but they also co-vary with temperature. The wind speed above the canopy was not related to the insect detection rate (*ρ* = 0.00, *p* = 0.99), probably because it does not represent the wind below the canopy. By day, at the scale of individual 10-min intervals, the temperature dependence was weakest in the morning (*ρ* = 0.18) and strongest in the afternoon (*ρ* = 0.34), so that the relation with temperature depends on the time of day. Nocturnal insect detection rates were related to the weather in a similar way: most strongly to temperature (*ρ* = 0.84 for the daily mean, *ρ* = 0.67 for 10-min intervals), less strongly to humidity (*ρ* = −0.63) and rain duration (*ρ* = −0.31), and not to wind (*ρ* = −0.13). Although most insects observed at night were probably attracted by the light, their number still varied with the weather, as is known for catches of light traps, which are larger on warm nights [25].

**Fig 7.**
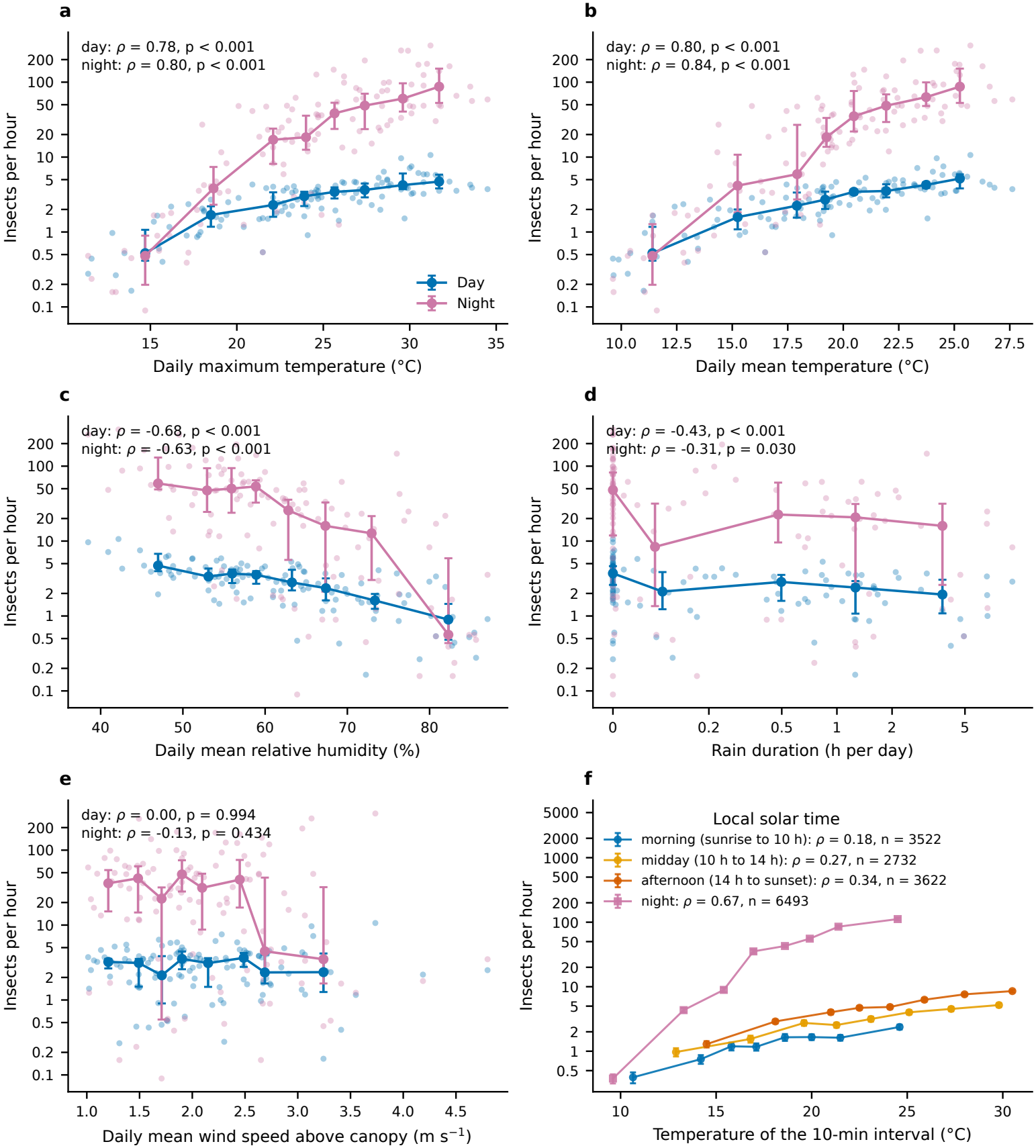
Insect activity and weather. Daily daytime (blue) and nighttime (pink) insect detection rate as a function of (a) daily maximum temperature, (b) daily mean temperature, (c) relative humidity, (d) rain duration and (e) wind speed above the canopy. Small dots: days; large symbols: median and interquartile range in bins with equal numbers of days; Spearman’s *ρ* and *p* (accounting for autocorrelation) in the panels. (f) Insect detection rate in individual 10-min intervals as a function of temperature, separately for morning, midday, afternoon and night (mean ± SE in bins with equal numbers of intervals).

### Rain

Of the 139 rain events, 81 started during the day: 59 light and 22 moderate and heavy rain events, with median durations of 20 and 105 minutes, respectively. On average, 65 % of the intervals of a moderate or heavy rain event were usable (the others were drop-rich or not recorded), and 14 of the 22 moderate and heavy rain events had a usable baseline for the insect detection rate, i.e. at least three usable 10-min intervals in the hour before the onset and at least one insect in them. Insects can also be counted while it rains: in the 106 usable intervals with at least 0.2 mm of rain per 10 minutes, the insects in the common volume had a similar size to that in dry intervals (median *D*_max_ 4.1 versus 4.1 mm), and image mosaics show insects with legs and wings. The daytime insect detection rate in these rain intervals was 2.1 per hour, compared with 3.4 per hour in dry intervals more than one hour away from rain at the weather station (22.2 versus 47.4 at night).

Fig. 8 shows the relative insect detection rate around the onset of the rain events. By day (Fig. 8a), the median of the dry control onsets stayed close to 1 (0.7–1.2) after the onset. After the onset of moderate and heavy rain events, the median was similar to that of the control onsets in the first 30 minutes (1.21 versus 1.00) and then fell to 0.1–0.4. After the onset of light rain events, the median fell to 0.1–0.5 already in the first 30 minutes. The bootstrap intervals are wide for both classes, probably due to the small sample size. At night (Fig. 8b), the median of the control onsets decreased after the onset to 0.5–0.8, following the diel cycle, and the median of light rain events was slightly lower (0.3–0.6). The median of the 11 moderate and heavy rain events at night varied between 0.5 and 1.5 without a clear decrease, with very wide bootstrap intervals.

**Fig 8.**
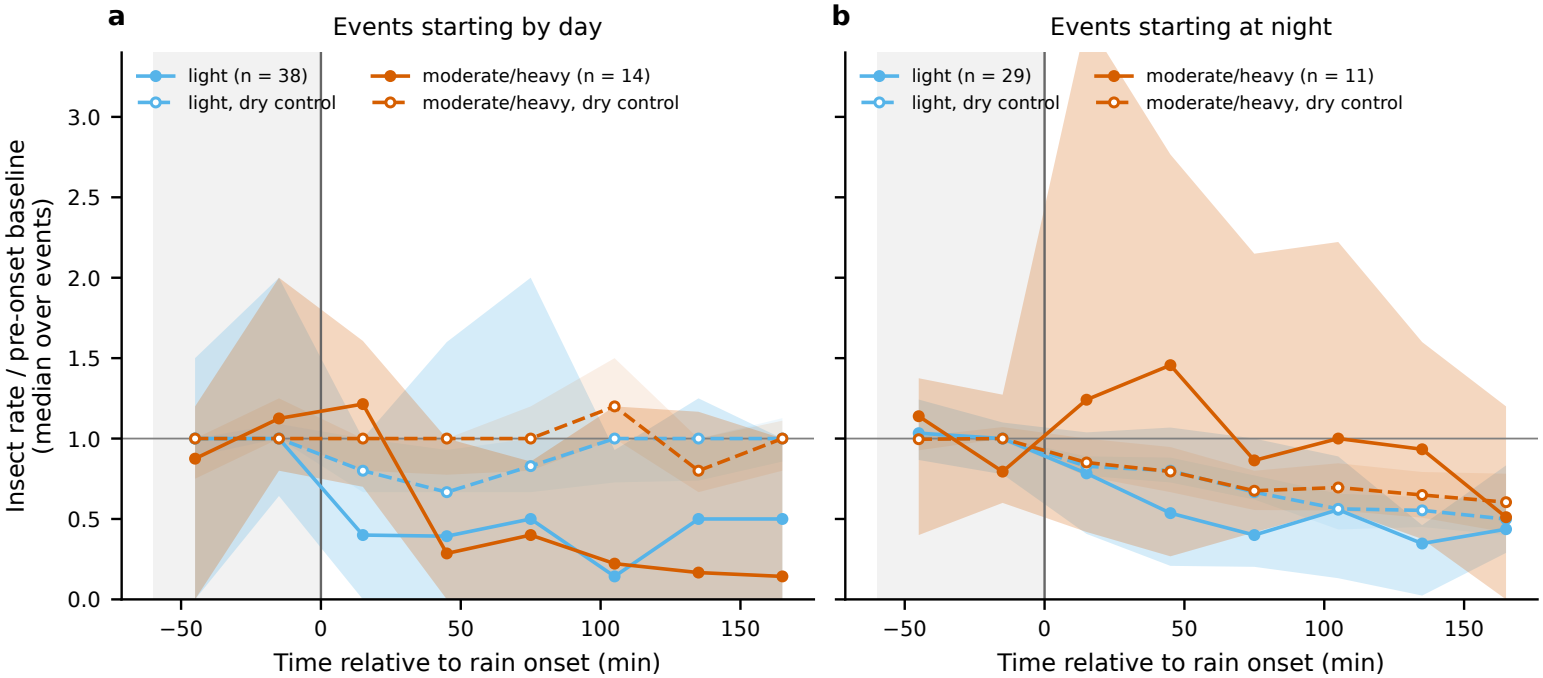
Rain events. Relative insect detection rate (insect detection rate divided by that in the hour before the onset of the rain event) as a function of the time since the rain onset, for light rain events and for moderate and heavy rain events combined, starting (a) by day and (b) at night, in 30-min bins (solid; median over rain events with its 95 % bootstrap interval; bins with fewer than three rain events are not shown), and for dry control onsets at the same time of day on other days (dashed). *n*: number of rain events with a usable insect detection rate baseline.

### Comparison with the Malaise trap

The Malaise trap and the VISSS sample different volumes with different mechanisms: the trap intercepts and retains insects over a large area, whereas the VISSS records passages through a volume of about a quarter of a litre (0.27 L for the median insect). Absolute numbers therefore cannot be compared, but the temporal variability can (Fig. 9). Over the 17 weekly samples, the daytime VISSS dry mass rate correlated with the Malaise biomass (*ρ* = 0.67, *p* = 0.031). Both were high from late June to mid July, lower in August and increased again towards early September, the VISSS dry mass much more than the trap biomass, before both decreased strongly in the second half of September. The lower values in August may correspond to a mid-season population crash, as known for aphids [50]. The daytime VISSS count correlated less (*ρ* = 0.53, *p* = 0.12), mainly because it increased from August to early September, when the Malaise biomass remained moderate; the VISSS dry mass was also relatively high in this period, but less so. The VISSS dry mass may thus represent the biomass caught by the trap better than the VISSS count, which is dominated by small insects, although with 17 samples the difference between the two correlations is small. The nocturnal VISSS counts and dry mass correlated with the Malaise biomass about as well as the daytime values (*ρ* = 0.62 and 0.65), as expected for the catch of a light trap that attracts insects from the surroundings; much of this correlation reflects the common decrease in autumn.

**Fig 9.**
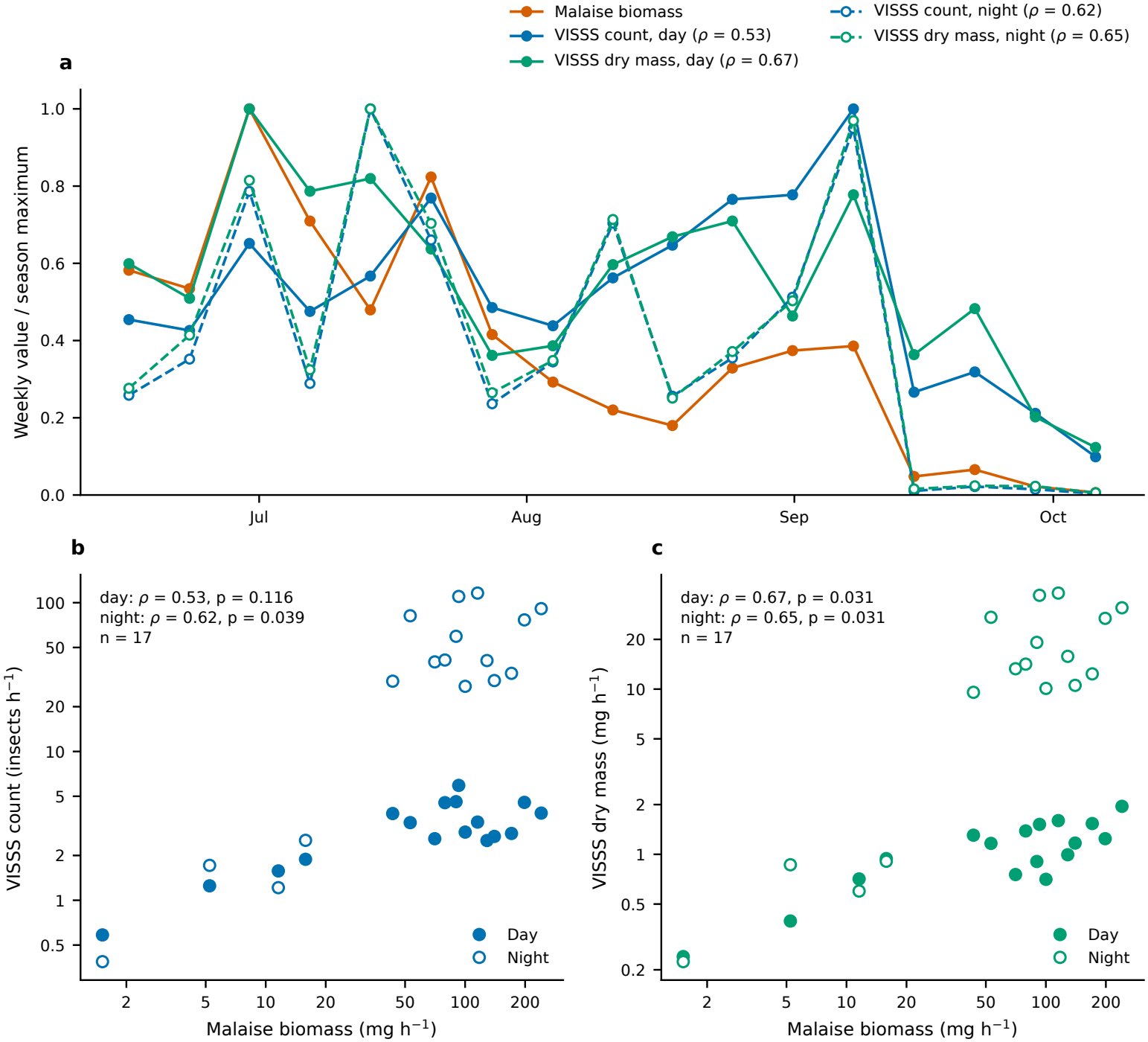
Comparison with the Malaise trap. (a) Weekly Malaise biomass and VISSS insect detection rate and dry mass rate of insects in the common observation volume by day (solid) and at night (dashed), each normalised by its maximum, with Spearman’s *ρ* between each VISSS series and the Malaise biomass in the legend. (b) VISSS insect detection rate and (c) VISSS dry mass rate by day (filled) and at night (open) as a function of the Malaise biomass per hour, with Spearman’s *ρ* and *p* (accounting for autocorrelation).

Because the insects in the common VISSS observation volume give a concentration, the catch of the trap can be related to it. If the trap catches a constant fraction of the insects around it, the biomass *M* of a sample is the time integral of the VISSS dry mass concentration *c*_*m*_ over the sample period times an effective sampling rate *k, M* = *k ∫ c*_*m*_ d*t*. The sampling rate *k* is not a volume flow of air, because insects fly actively, and it relates the wet mass of the catch to a dry mass. For the 16 weekly samples in which at least half of the day and of the night were usable, a least-squares fit with the daytime concentration gives *k* = 370 m^3^ h^−1^ (95 % interval 230–1 160 m^3^ h^−1^). This is only an order of magnitude: the catch varied between 0.19 and 6.00 times the fitted value, so that the fit predicts the individual weekly catches worse than their mean (*R*^2^ = −0.45), and because the trap also catches at night, *k* is an upper estimate of the daytime sampling rate.

## Discussion

### Sampling volume and repeated counts

The VISSS counts insects in a small volume. Restricting the analysis to insects seen by both cameras defines this volume by the geometry of the instrument (0.27 L for the median insect), so that concentrations can be derived and the smaller volume for large insects can be corrected for. The price is a smaller sample: including insects seen by one camera only would increase the sample size 7-fold, but their sampling volume is not defined, because the distance from the focal plane up to which an insect is detected depends on its size and contrast. Insects that return to the volume after more than one second are counted again; this affects the insect detection rate but not the concentration, which counts the time spent in the volume. During the day the effect is probably small, because on average only 3.2 insects per hour passed, but at night, when insects circle the light, repeated counts dominate the insect detection rate.

### Light attraction

The VISSS was designed for snowfall, where the illumination does not affect the observed particles. Insects, in contrast, react to the green backlights (530 nm). At night, the backlights are the only light source in the dark forest, and many nocturnal insects fly towards point sources of light and stay close to them [49]. Their wavelength lies close to the sensitivity maximum of the green photoreceptors that most insects have, and short and medium wavelengths such as blue and green attract more insects than long wavelengths [36]. Although the backlights are on for less than 1 % of the time due to the short exposure time of the cameras, they flash 140 times per second, which is probably faster than the slow photoreceptors of nocturnal insects can resolve, so that the insects perceive a continuous light. That this attraction, and not natural activity, dominates the nocturnal observations is supported by the longer time that larger insects spend in the image at night and by the stronger nocturnal maximum of the intermediate size classes (see Results). The nocturnal counts therefore do not represent natural nocturnal activity in the undisturbed forest. They are, however, not meaningless: like the catch of a light trap, they followed temperature, humidity and the Malaise catch about as closely as the daytime counts. If the region from which the light attracts insects were known, the nocturnal counts could even be converted to concentrations. The VISSS could also be used to study the attraction of insects to artificial light at night [49], which is a major concern for nocturnal insects. For monitoring natural activity, an illumination that insects perceive less, for example in the near infrared, could reduce the attraction.

### Which insects are sampled

The VISSS samples insects flying at about 1.7 m above the ground in a forest clearing, similar to the Malaise trap, which also samples flight activity close to the ground. Neither method samples all arthropods: the VISSS misses insects larger than the observation volume (for example dragonflies or large butterflies, which are rarely fully imaged) and insects that avoid the instrument, and the Malaise trap also catches crawling arthropods and is biased towards insects that fly upwards when they hit an obstacle [51]. The correlation of the weekly dry mass suggests that both methods capture a similar seasonal variation of flight activity, but not that they sample the same taxa.

### Size and dry mass

The size of an insect in the common volume is taken from the camera with the sharper images; 78 % of the sample are sharp in that camera, and the others are moderately blurred, which enlarges the outline and with it *D*_max_ and the FWL. The body length is estimated from projections of moving insects, which is why an upper percentile over the frames is used. The separation of body and wings by grey level fails for dark wings and for veins or legs that are about as thick as the body, and it does not work well for small insects of a few tens of pixels. The FWL does not depend on this separation, but it is derived from the extent of body and wings together with a single factor for all insects, so that it depends on the wing shape and on how often the wings are seen spread. The factor itself was determined with only 103 insects. The dry mass relationship [44] was derived for Ichneumonidae and is applied here to all insects, so that the absolute dry mass is uncertain, but relative changes are meaningful as long as the composition does not change much.

### Rain

The VISSS distinguishes raindrops from insects by their round shape and their short presence in the image, which also allows a rain flag at 10-min resolution that detects the onset of rain events earlier than the weather station above the canopy. For insects in the common volume, the separation also works in rain, because a raindrop crosses the image within one frame and is not matched in several frames. Only when a camera records tens of thousands of drops within 10 minutes are the drops of successive frames linked into long tracks that match by chance, so these intervals had to be excluded, and insect activity in the most intense parts of rain events remains unobserved. Identifying and removing the drops within the tracks could make these intervals usable. By day, rain reduced insect flight activity below the canopy: from 30 minutes after the onset of moderate and heavy rain events, the median relative insect detection rate in the intervals that were not drop-rich was 0.1–0.4, whereas it stayed close to 1 for the dry control onsets at the same time of day. Light rain events showed a similar decrease, but the bootstrap intervals are wide for both classes. The reduction after moderate and heavy rain set in only about 30 minutes after the onset of rain at the weather station, which may partly reflect that the weather station above the canopy and the VISSS below it do not see the onset at the same time; with 14 rain events, the timing needs to be confirmed with more data.

## Conclusions

The VISSS, an instrument built for snowfall detection, can monitor flying insects continuously and without harm. Over four months in a floodplain forest in Central Germany, it counted and sized 51 349 insects in the common observation volume of its two cameras, which gives concentrations (0.4 insects per m^3^ by day). Daytime insect activity increased with temperature and decreased with humidity. Moderate and heavy rain reduced it from about 30 minutes after the onset (median 0.1–0.4 of the rate before the rain). The weekly dry mass correlated with the Malaise trap biomass (*ρ* = 0.67), mainly through the common decrease in autumn. Relating the trap catch to the VISSS dry mass concentration gives an effective sampling rate of the trap of the order of a few hundred m^3^ h^−1^. At night, insects attracted by the light of the instrument dominate the counts, which then behave like the catch of a light trap and do not reflect natural activity. The main limitations are the small sampling volume, repeated counts and the missing taxonomic identification. Future work should use an illumination that does not attract insects and build a library of identified insect images that can train automatic classification [52]. Such a classification could use the wingbeat frequency of an insect in addition to its shape. Because VISSS instruments are operated at several meteorological sites (Fig. 1c), insect observations could be obtained as a by-product of precipitation measurements.

## Acknowledgements

This work was funded by the Saxon State Ministry for Science, Culture and Tourism (SMWK; grant number 3-7304/44/4-2023/8846). RvK was funded by the German Federal Ministry of Research, Technology and Space (BMFTR; grant number 03LW0654 to the LEPMON project) and the DFG (grant number FZT 118 to iDiv). Supported by the Open Access Publishing Fund of Leipzig University. No funder took an active role in the research. The authors declare no conflict of interest.

## Use of artificial intelligence tools

Claude (Anthropic; mainly the models Opus 5.5 and Sonnet 5.5) updated, formatted, and extended the code for the insect processing, the data analysis and the figures. The image processing itself does not use artificial intelligence. The code was checked with automated tests and a manual review of insect and drop images, and the forewing length was calibrated with 103 manually measured insects. Further, Claude was used to revise and update the manuscript text. Parts of the results section were written by Claude. The authors reviewed the code, the results and the text and take full responsibility for the content.

## Author contributions

FA: Conceptualization, Investigation, Software, Visualization, Writing – Original Draft Preparation. LvW: Investigation, Writing – Review & Editing. RvK: Conceptualization, Writing – Review & Editing. HKL: Conceptualization, Writing – Review & Editing.

RR: Conceptualization, Investigation, Writing – Review & Editing. ML: Writing – Review & Editing. JQ: Funding Acquisition, Writing – Review & Editing. MM: Conceptualization, Investigation, Software, Visualization, Supervision, Writing – Original Draft Preparation, Writing – Review & Editing.

## Data and code availability

The VISSS level 3 insect data are available on Zenodo together with the ancillary data and the processing settings (https://doi.org/10.5281/zenodo.24907315). Due to its size, the raw video has not been uploaded to a repository and is available from the authors on request.

The code of the insect processing and of the figures is available at https://github.com/maahn/VISSSinsects (version 0.1.0, archived on Zenodo [40]) under the GNU General Public License v3.0 or later. It builds on VISSSlib version 1.2.3 [34], available at https://github.com/maahn/VISSSlib.

## Appendix

**Table A1.** Processing parameters.

|  |  |
|---|---|
| Level 1: background subtraction threshold | 75 |
| Level 1: skip frame if objects > | 1 000 |
| Level 1: minimum *D*<sub>max</sub> [px] (mm) | 15 (0.88) |
| Level 1: minimum contrast [grey levels] | 50 |
| Level 1: contour merge distance [px], final opening [px] | 10, 3×3 |
| Level 1: opening for the leg-free length [px] | 8 |
| Raindrops: aspect ratio >, complexity < | 0.75, 1.15 |
| Level 2: maximum gap [frames] | 140 |
| Level 2: maximum displacement [px] | 150 |
| Level 3: minimum share of frames with a detection in an adjacent frame [%] | 50 |
| Level 3: median leg-free length / FWL | 1.49 |
| Sample: minimum number of matched frames | 3 |
| Sharp image: minimum median sharpness index | 100 |
| Rain flag: drops ≥, share of detections ≥ [%] | 20, 10 |
| Drop-rich interval (rain flag, not usable): drops ≥ | 30 000 |

## Notes

### Competing Interest Statement

The authors have declared no competing interest.

